# SMC5/6 cooperates with fork-protection factors to restrain transcription

**DOI:** 10.64898/2026.12.11.773418

**Authors:** Barbora Stefanovie, Siarhei Paliavoi, Veronika Novysedlakova, Lenka Mahrik, Iva Slaninova, Silvia Bagelova Polakova, Peter Kolesar, Jan J. Palecek

## Abstract

Structural Maintenance of Chromosomes (SMC) complexes are essential guardians of genome integrity. Of these, the SMC5/6 complex remains the least understood, despite playing pivotal roles in replication fork protection, the resolution of recombination intermediates, and transcriptional suppression. Through a combination of transcriptomics, genetic interaction mapping, and protein-protein interaction studies, we show that SMC5/6 deficiency leads to a specific loss of transcriptional silencing in fission yeast. SMC5/6 cooperates with the fork-protection factors (including Fml1, Mus81) and with Dcr1 to restrain transcription. Interestingly, Atf1 loss suppresses the transcriptional and DNA-damage phenotypes of SMC5/6 mutants, indicating that gene induction is predominantly driven by an Atf1-mediated stress response pathway.

**Graphical abstract:** 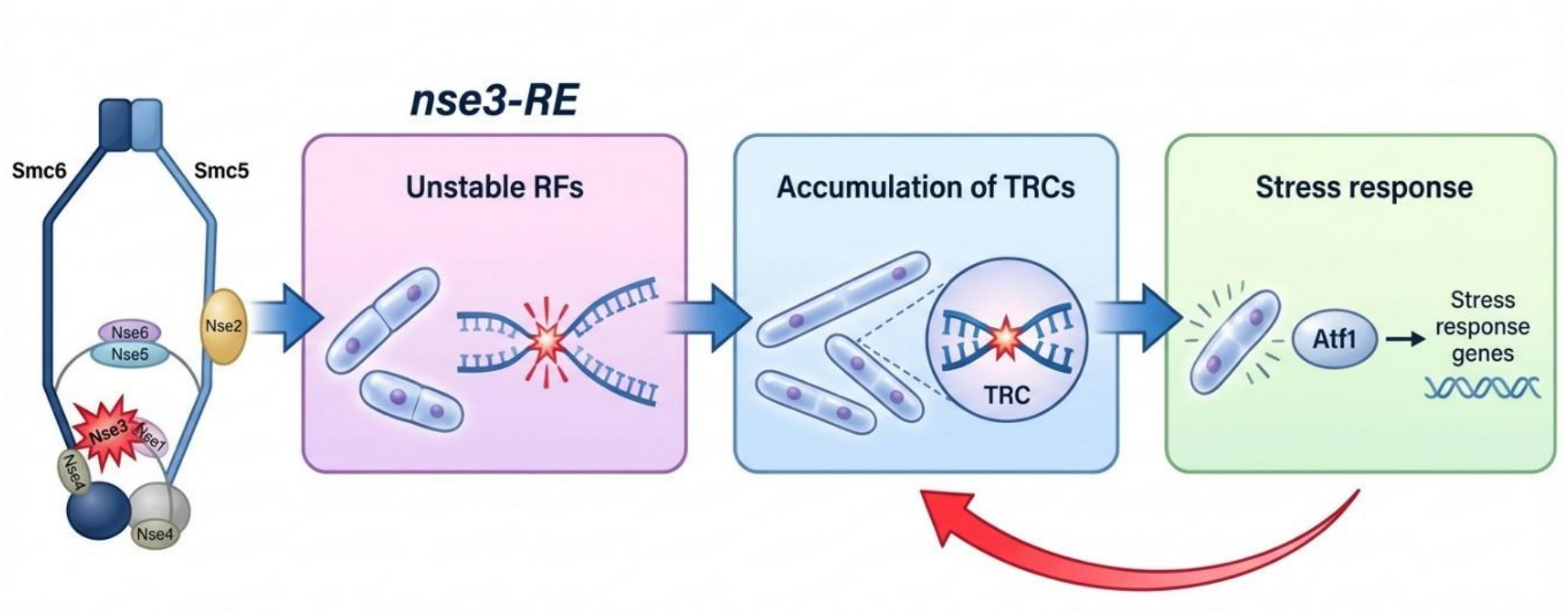

**Article summary:** Researchers investigated how the Structural Maintenance of Chromosomes 5/6 (SMC5/6) protein complex protects genome stability and silences genes in fission yeast. The team studied the effect of the *nse3-RE* mutation and discovered the following key findings:

- SMC5/6 cooperates with the replication fork protection factors (Fml1 and Mus81) and with Dcr1, which helps to resolve transcription-replication collisions, to keep specific genes turned off.
- The loss of the stress-activated protein Atf1 partially reversed both the abnormal gene transcription and hydroxyurea sensitivity caused by the SMC5/6 mutation.

These results show that SMC5/6 prevents DNA replication stress from triggering widespread cellular stress responses, offering crucial insights into how cells maintain healthy chromosomes.

## Introduction

Faithful genome maintenance in eukaryotes relies on three conserved Structural Maintenance of Chromosomes (SMC) complexes: cohesin, condensin, and SMC5/6. Among them, SMC5/6 remains the most enigmatic, despite its increasingly recognized importance in safeguarding genome stability during DNA replication and in response to genotoxic stress (Paleček et al. 2019; Peng and Zhao 2023; Roy et al. 2024). The complex comprises the SMC5 and SMC6 ATPases and six non-SMC elements (Nse1–Nse6) (Sergeant et al. 2005), including the SUMO ligase Nse2 and the ubiquitin ligase Nse1 (Andrews et al. 2005; Kolesar et al. 2022). Recent structural and single-molecule studies further indicate that SMC5/6 can extrude DNA loops (Pradhan et al. 2023; Jeppsson et al. 2024), suggesting functions in shaping chromatin topology.

SMC5/6 is best known for its role in homologous recombination (HR) and contributions to genome stability through extensive interactions with DNA-processing enzymes. It cooperates with the Fml1/Mph1 and Rqh1/Sgs1 helicases to prevent aberrant recombination, resolve joint molecules, suppress R-loops, and stabilize perturbed replication forks (Chen et al. 2009; Bonner et al. 2016; Lafuente-Barquero et al. 2017). Recently, SMC5/6 has emerged as a regulator of transcription and chromatin organization. It restricts transcription from extrachromosomal and viral DNA, preferentially binds positively supercoiled substrates, and can initiate loop extrusion in a transcription-coupled manner (Peng and Zhao 2023; Jeppsson et al. 2024). Lately, the human SMC5/6 complex has been shown to preserve fork integrity by resolving transcription-replication conflicts (TRCs). The human SMC5/6 complex binds positively supercoiled DNA at TRCs, recruits the BTRR (BLM/TOP3A/RMI1/RMI2) complex that directly resolves the TRCs, or further recruits FANCM to activate the FANCD2 pathway to resolve TRCs (Wu et al. 2026).

In this study, we investigated the *nse3-R254E* mutation, which impairs the dsDNA binding of the SMC5/6 complex (Zabrady et al. 2016). This hypomorphic mutation is characterized by deregulated SMC5/6 chromatin binding and increased sensitivity to DNA-damaging agents, predominantly hydroxyurea (HU) (Zabrady et al. 2016; Etheridge et al. 2021; Mahrik et al. 2023). We identified several factors acting at stalled replication forks and TRCs that are epistatic to *nse3-RE* and affect expression at the tested loci. The massive gene upregulation in the *nse3-RE* mutant cells is likely driven by unprotected replication forks and/or unresolved TRCs that trigger a stress response. This response is dependent on the principal stress-response transcription factor Atf1, as the upregulation is suppressed in *atf1Δ* cells. Our findings position the SMC5/6 complex as a crucial factor in instability-prone genomic regions, where it stabilizes replication forks and helps to prevent TRCs, thereby maintaining genome integrity.

## Materials and methods

### Yeast strains

Schizosaccharomyces pombe strains were cultured following standard protocols in yeast extract medium with supplements (YES; (Petersen and Russell 2016)). Genetic manipulations were performed according to established procedures (Moreno et al. 1991). The genotypes of all strains used in this study are listed in Table S1. To evaluate their sensitivity to DNA-damaging agents, strains were grown to an OD600 ≈ 1, tenfold serially diluted, and spotted onto YES media with indicated amounts of DNA-damaging agents. Plates were then incubated at 28 °C for 3 days and scanned.

### RNA-seq

#### RNA-seq library preparation, read processing and mapping

RNA from the wt and *nse3-RE* asynchronous strains was isolated and processed as described (Misova et al. 2021). PolyA-enriched paired-end RNA-seq libraries were prepared and sequenced (Novogene, Illumina). Read quality was assessed with FastQC and MultiQC (v0.12.1 and v1.21 1.21). Reads were then trimmed with Trimmomatic v0.39 to remove Illumina adapters and low-quality bases (4-nt sliding window, mean Phred quality ≥ 20); reads shorter than 20 nt were discarded. Trimmed reads were aligned to the *S. pombe* genome (972 h-, ASM294v3, February 2024 release) using HISAT2 v2.2.1 (Kim et al. 2015) and SAMtools v1.18 (Ramírez et al. 2016; Bonfield et al. 2021). Coverage tracks were generated with bamCoverage (CPM normalisation) and averaged across replicates.

### Quantification and differential expression

Fragments were assigned to annotated genes using summarizeOverlaps (GenomicAlignments, mode “Union”, strand-specific, paired-end fragments counted). TPM values were calculated for sample comparisons. Differential expression was analysed with DESeq2 from raw counts, with the cultivation run included as a batch covariate. We adjusted p-values with the Benjamini–Hochberg method and considered genes with adjusted p-values ≤ 0.05 differentially expressed.

### RNA isolation and RT-qPCR

Cells were cultured in 10 mL YES medium to an OD600 ≈ 0.4, harvested by centrifugation (1000 g, 1 min), washed in 1 mL sterile water, transferred to 2 mL screw-cap tubes, pelleted again, and flash-frozen in liquid nitrogen. RNA isolation and reverse transcription were performed as described previously (Kolesar et al. 2026).

qPCR reactions (20 μL total volume) contained 5 ng of cDNA, 4 pmol of each primer (Table S2), and 1× HOT FIREPol EvaGreen qPCR Mix Plus (Solis BioDyne, Estonia). Amplification was performed on a StepOnePlus Real-Time PCR System (Applied Biosystems, Thermo Fisher Scientific, Waltham, MA, USA) with the following cycling conditions: 12 min at 95 °C; 40 cycles of 95 °C for 15 s, 60 °C for 20 s, and 72 °C for 20 s. Signal normalization was carried out using the *act1* reference gene.

### Yeast two-hybrid assay

We used the GAL4-based yeast two-hybrid assay to analyze *S. pombe* interactions. The pGADT7 or pACT2 (carrying the GAL4 transcription activation domain) and pGBKT7 (carrying the GAL4 DNA-binding domain) plasmids with corresponding genes were co-transformed into the *S. cerevisiae* strain PJ69–4a and selected on plates lacking leucine and tryptophan. Strains were then grown to an OD600 ≈ 1 and fivefold serially diluted. Activation of the reporter genes was analyzed on media lacking leucine, tryptophan, and histidine (without or with 1 mM 3-aminotriazole) or adenine. Cells were grown for 3 days at 28 °C and scanned. Nse3-pGADT7 construct was described previously (Sergeant et al. 2005). The CDS of Fml1 was amplified using primers oPK50+oPK59 (Table S2) and cloned into the BamHI site of the pGBKT7 vector using the In-Fusion cloning system (Takara, Japan).

### Statistical analysis

For the RNA-seq, P-values were adjusted with the Benjamini–Hochberg method, and genes with an adjusted p-value ≤ 0.05 were considered differentially expressed.

For the RT-qPCR experiments, significance was assessed by two-tailed Student’s t-tests, comparing each strain to wt (ns, P > 0.05; *P < 0.05; **P < 0.01; ***P < 0.001).

## Results

### SMC5/6 defects lead to robust transcription upregulation

Previous studies, including our own work, suggested that the SMC5/6 complex contributes to transcriptional regulation. To explore this function comprehensively, we performed RNA-seq on asynchronous *S. pombe* cells carrying the *nse3-R254E* allele (hereafter *nse3-RE*), which reduces the affinity of SMC5/6 for DNA and impairs complex recruitment to chromatin (Zabrady et al. 2016; Etheridge et al. 2021; Mahrik et al. 2023). The mutation caused widespread transcriptional changes: 1,254 genes (10% of the 12,684 analyzed genes) were upregulated more than 1.5-fold, whereas only 47 genes were significantly downregulated (below this threshold) (Table S3). Notably, many affected loci resided in subtelomeric regions or near long terminal repeats (LTRs) (Figure S1A, B), similar to our previous *dbl2Δ* RNA-seq data (Misova et al. 2021).

Among the loci exceeding the 1.5-fold cutoff, non-coding RNAs (ncRNAs) were over-represented. However, the enrichment of ncRNAs among strongly deregulated transcripts likely reflects their low basal expression levels: ncRNAs averaged 37 reads per gene, compared with 3,072 reads per gene for protein-coding genes. Therefore, small absolute increases in ncRNA abundance result in large fold changes (e.g., an increase of five reads corresponds to a 1.5-fold change from a baseline of 10 reads, but only a 1.005-fold change from 1,000 reads). Accordingly, analysis of all statistically significant changes (Table S3, padj < 0.05) revealed that the majority of affected genes (70%) were protein-coding, and we therefore further focused on their most robust representatives as a readout of the transcriptional regulation defect.

To test whether other SMC5/6 subunits contribute to the observed transcriptional changes, we examined the expression of representative genes across *smc5/6* mutants (Figure 1A). Mutants *smc6-X*, *smc6-74*, *nse6Δ*, and the SUMO-ligase-deficient *nse2-SA* all exhibited increased expression comparable to *nse3-RE* (Figure 1B), demonstrating a repressive role of SMC5/6 in *S. pombe*.

**Figure 1.**
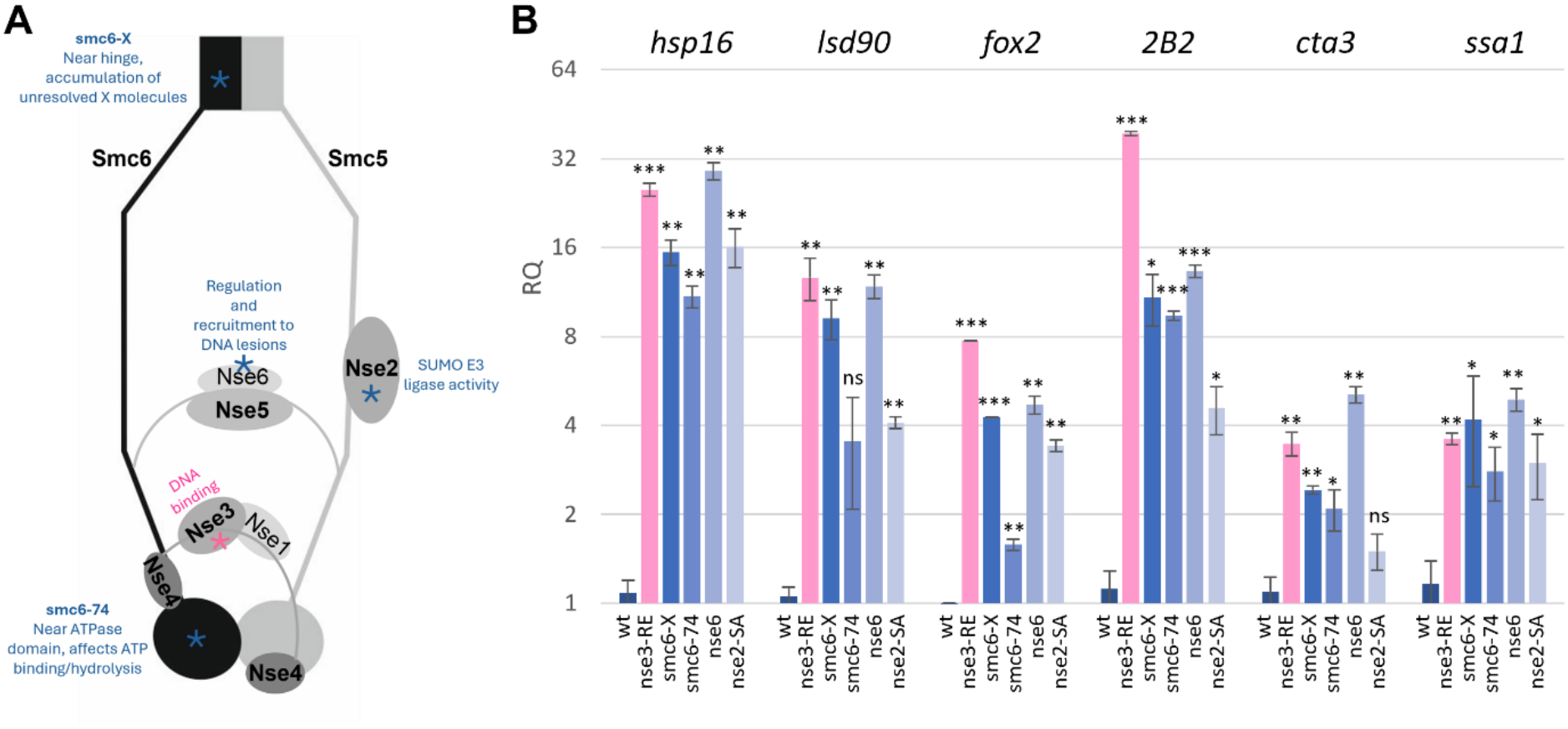
The SMC5/6 mutants show an upregulation at the tested loci. (**A**) Schematic representation of the SMC5/6 subunits and their associated mutations. (**B**) Multiple SMC5/6 mutants exhibit similar induction of representative loci hsp16(SPBC3E7.02c), lsd90(SPBC16E9.16c), fox2(SPAC4H3.08), 2B2(SPBPB2B2.08), cta3(SPBC839.06) and ssa1(SPAC13G7.02c). RNA from exponentially growing cultures (OD600 ≈ 0.4) was analyzed by RT-qPCR. Transcript levels are shown relative to wild type and normalized to *act1*. Mean ± SD of two to three biological replicates is shown. Significance was assessed by two-tailed Student’s t-tests, comparing each strain to wt (ns, P > 0.05; *P < 0.05; **P < 0.01; ***P < 0.001).

### Genetic and physical interactions link the SMC5/6 repressive role to the stability of RFs

Next, we compared the upregulation profile of the *nse3-RE* mutant with our *dbl2Δ* transcriptomic data (Misova et al. 2021) and datasets for other DNA repair proteins. Comparisons revealed extensive overlap of upregulated protein-coding genes among *nse3-RE* and the deletion mutants *dbl2Δ* (55%), *mus81Δ* (73%), and *rad51Δ* (73%) (Figures 2A and S2A), suggesting similar roles in transcriptional repression. Similarly, substantial overlaps were also observed with mutants in chromatin regulators such as the HIRA complex (*hip1Δ*, 39%; *slm9Δ*, 35%)(Anderson et al. 2009), the Clr6 histone deacetylase (*clr6-1*, 51%)(Hansen et al. 2005) and the histone acetyltransferase *mst1-LS* (60%)(Nugent et al. 2010)(Figure S2A). These correlations suggest that the SMC5/6-dependent repression may operate together with different cellular pathways, including DNA repair and chromatin remodelling (Misova et al. 2021).

**Figure 2.**
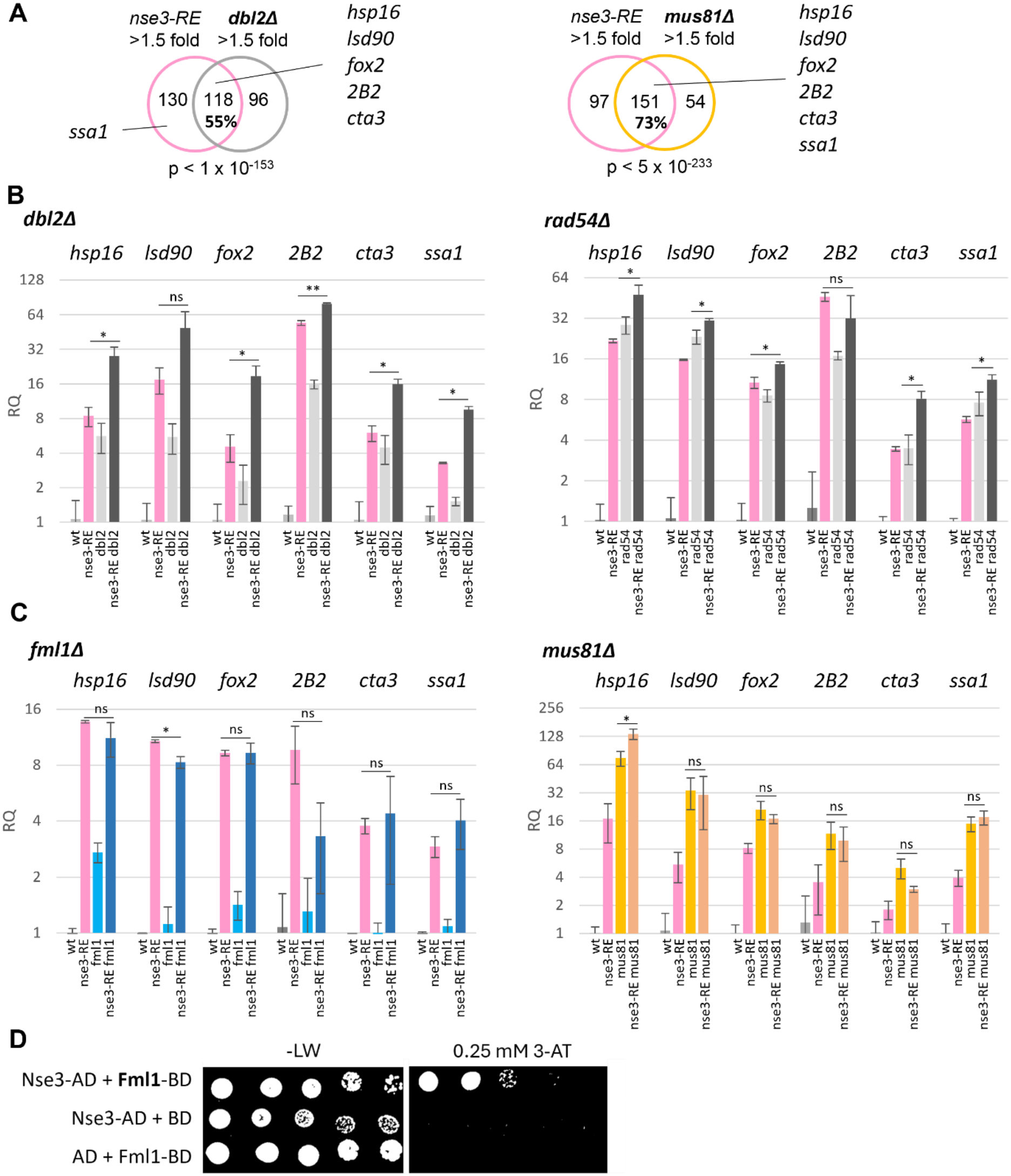
Fml1 and Mus81 act in the same pathway as the SMC5/6 complex to regulate gene expression. (**A**) Overlap between genes upregulated >1.5-fold in *nse3-RE* and those deregulated in selected mutants (Misova et al. 2021). Only genes represented in both datasets were compared. P-values indicate the probability of observing the overlap by chance (calculated using http://nemates.org/MA/progs/overlap_stats.html). (**B**) Genetic interactions in gene-expression assays identify Dbl2 and Rad54 factors that act independently of the SMC5/6 complex. (**C**) Genetic interactions in gene-expression assays identify Fml1 and Mus81 factors that act together with the SMC5/6 complex. Indicated strains were analyzed as in Figure 1B, except that significance was assessed by comparing each double mutant with *nse3-RE, fml1Δ*, or *mus81Δ*, respectively. (**D**) Yeast two-hybrid analysis of Nse3-Fml1 interaction. Plasmids expressing the indicated genes (or empty-vector controls) were co-transformed into *S*. *cerevisiae* PJ69-4a, grown to OD600 ≈ 1, tenfold serially diluted, and spotted onto media lacking leucine and tryptophan (-LW) or lacking leucine, tryptophan, and histidine with the addition of 0.25 mM 3-aminotriazole (-LWH+0.25 mM 3-AT). Plates were incubated at 30°C for 3 days.

Based on the strong transcriptomic overlap with the above factors, we constructed double mutants of these factors with *nse3-RE*. Epistasis or suppression of transcriptional upregulation was interpreted as evidence that two factors act in the same silencing process, whereas additive interactions indicated functional independence. Surprisingly, the Dbl2-dependent silencing pathway we previously described (Misova et al. 2021) proved largely independent of the SMC5/6-associated pathway, as the *nse3-RE dbl2Δ* double mutant exhibited significantly higher transcription levels than single mutants (Figure 2B). Moreover, an additional HR mutant defective in DSB repair, *rad54Δ,* showed additive effects with *nse3-RE* (Figure 2B). This additivity indicates that the HR mechanism involving these factors is not engaged in the SMC5/6-dependent process.

Conversely, epistasis or suppression with *nse3-RE* was observed for most tested genes encoding HR factors involved in stabilizing stalled RFs (*fml1Δ, mus81Δ,* and *rad51Δ* mutants; Figures 2C and S2B). Among the factors likely involved in the SMC5/6-associated pathway, Fml1 deletion produced the mildest phenotype. On its own, *fml1Δ* caused only a modest (1–3-fold) increase in expression of the tested genes. Nevertheless, Fml1 clearly functioned within the process, as indicated by epistasis with *nse3-RE* (Figure 2C) and *rad51Δ* (Figure S2C). In contrast, *fml1Δ* was additive with *dbl2Δ* (Figure S2D), further suggesting a different pathway for Dbl2.

To support the above genetic interactions and map the process at the molecular level, we performed yeast two-hybrid assays. Interestingly, Fml1 showed interaction with the Nse3 subunit (Figure 2D), providing a mechanistic link to stabilization of stalled replication forks.

### SMC5/6-associated pathway factors modulate *nse3-RE* HU sensitivities

Given the established functions of SMC5/6 and the previously described factors in stabilizing stalled RFs, we tested the double mutants for sensitivity to hydroxyurea (HU), which blocks RF progression, and to various DNA-damaging agents. Interestingly, the HU phenotypes mirrored transcriptional interaction patterns, where every double mutant classified as additive in transcriptional effects with *nse3-RE* tended to show additive interactions in HU sensitivities (Figures 3A and S3A). Conversely, mutants epistatic to or suppressive in gene-expression assays also suppressed *nse3-RE* HU sensitivity (Figures 3B and S3B). The suppression suggests that complete pathway loss is better tolerated than the partial dysfunction imposed by impaired SMC5/6, consistent with a model in which compromised SMC5/6 is a dominant impediment to genome maintenance (Chavez et al. 2011; Tapia-Alveal and O’Connell 2011). Together, these results indicate that transcriptional upregulation is not an isolated phenotype; rather, it reflects a broader defect in an SMC5/6-centered genome-maintenance pathway essential for managing replication stress.

**Figure 3.**
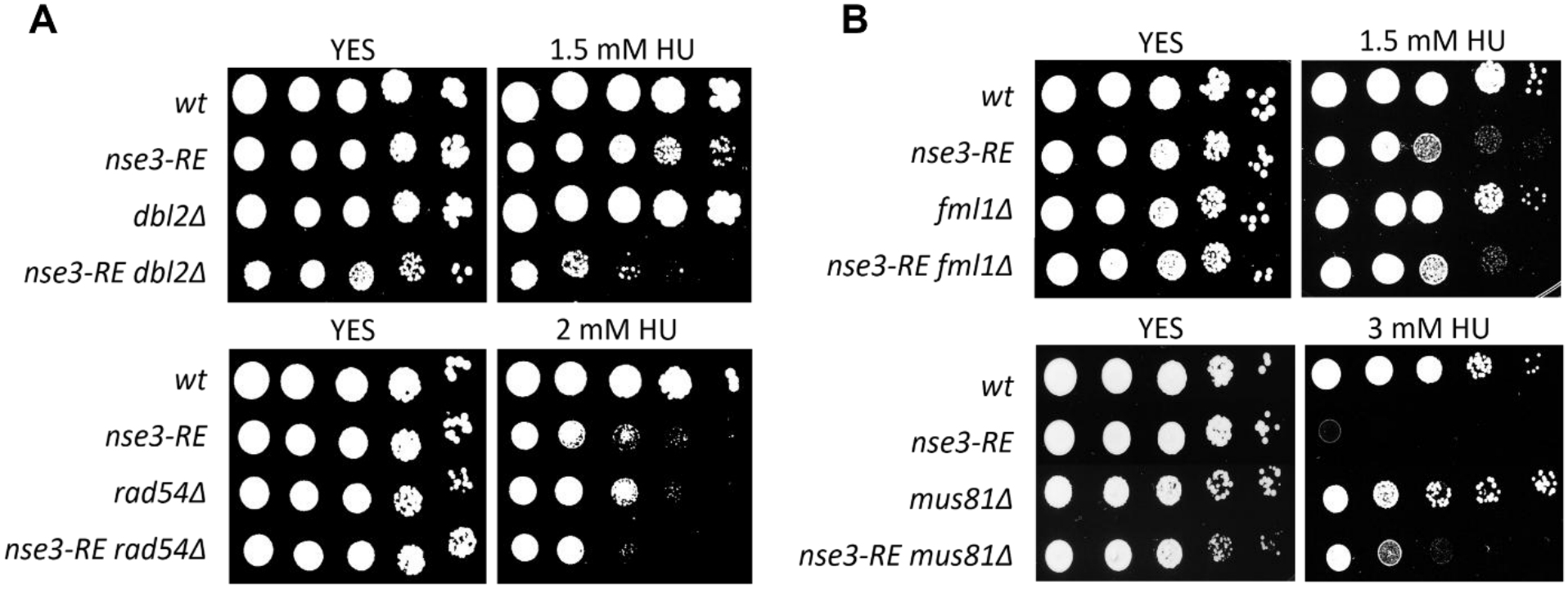
Sensitivities of double mutants on HU mimic the results from gene-expression assays. (**A**) Sensitivity assays of *dbl2Δ* and *rad54Δ*, which act independently of SMC5/6, show additivity with *nse3-RE* on HU. (**B**) Sensitivity assays of *fml1Δ* and *mus81Δ*, which cooperate with the SMC5/6 complex, reveal epistasis with the *nse3-RE* on HU plates. *S*. *pombe* strains were grown to OD₆₀₀ ≈ 1, tenfold serially diluted, and spotted on YES medium containing the indicated concentration of HU. Plates were incubated at 28 °C for 3-7 days.

### Dcr1 acts as another component within the SMC5/6-associated transcription regulation

Based on these findings, which link replication fork factors to transcriptional regulation, we extended our analysis to factors involved in managing transcription-replication collisions (TRCs). As Dcr1 has been shown to resolve TRCs by displacing stalled RNA pol II at the 3’ end of transcribed genes, we first compared our *nse3-RE* RNA-seq and the published *dcr1Δ* RNA-seq data and found 47% overlap between the datasets (Castel et al. 2014) (Figure 4A). Next, we analyzed the transcription levels of selected genes and the HU sensitivity of the *nse3-RE dcr1Δ* double mutant. The transcriptional assay revealed an epistatic relationship between *nse3-RE* and *dcr1Δ* at 4 out of 6 tested loci (Figure 4B). Moreover, *dcr1Δ* suppressed the severe HU phenotype of the *nse3-RE* mutant (Figures 4C and S3C), suggesting that Dcr1 is another component of the SMC5/6-associated process.

**Figure 4.**
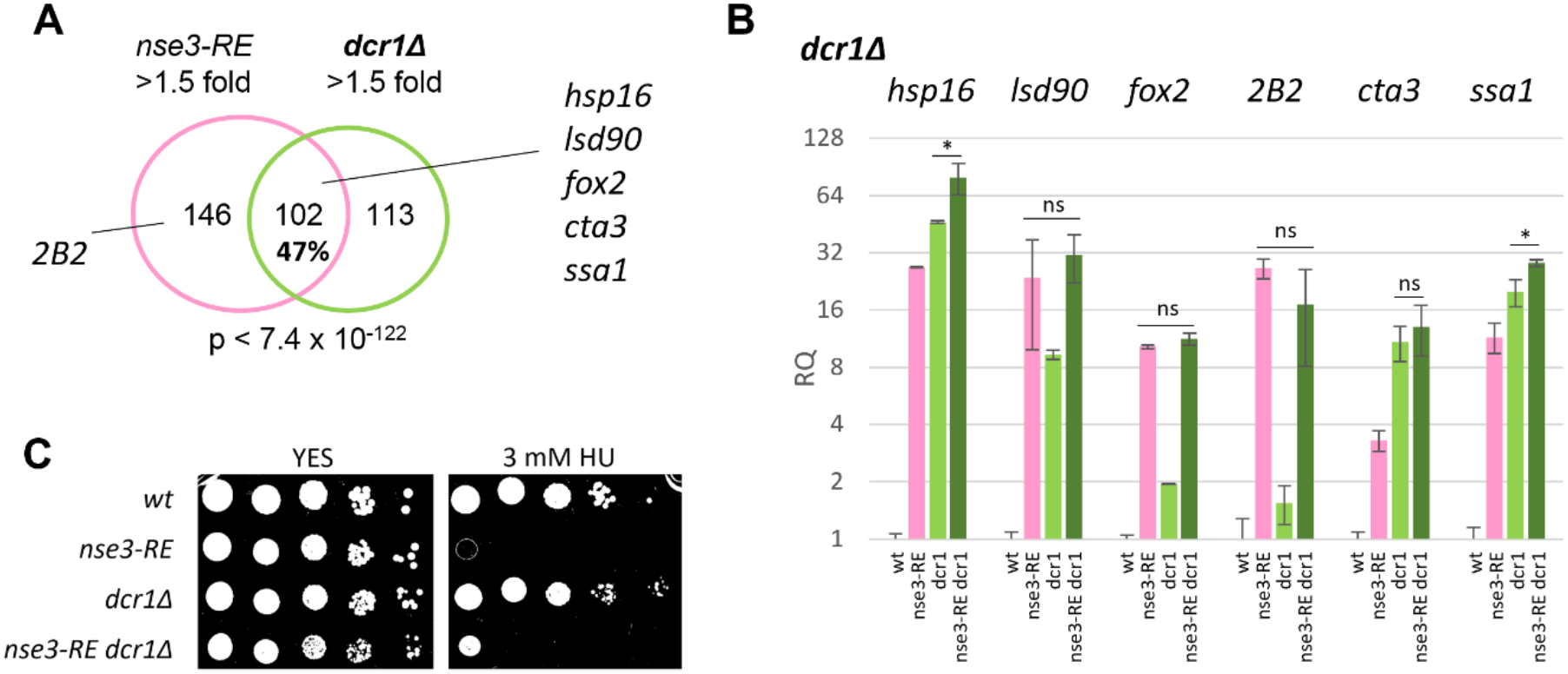
Dcr1 is epistatic to SMC5/6 and suppresses the *nse3-RE* sensitivity at HU. (**A**) Overlap between genes upregulated >1.5-fold in *nse3-RE* and *dcr1Δ* (Cheng et al. 2025). Only genes represented in both datasets were compared. P-values indicate the probability of observing the overlap by chance (calculated using http://nemates.org/MA/progs/overlap_stats.html). (**B**) Genetic interactions in the gene-expression assay show epistasis between *dcr1Δ* and *nse3-RE*. The indicated strains were analyzed as in Figure 2. (**C**) *dcr1Δ* suppresses the *nse3-RE* sensitivity to HU. *S*. *pombe* strains were grown to OD600 ≈ 1, tenfold serially diluted, and spotted onto YES medium containing the indicated concentrations of HU. Plates were incubated at 28°C for 3 days.

### Deletion of the Atf1 transcription factor partially suppresses *nse3-RE* phenotypes

To further understand the upregulation profile in the *nse3-RE* mutant, we performed gene expression analysis (differentially regulated genes under different conditions) using the AnGeLi tool, specifically designed for the *S. pombe* model organism (Bitton et al. 2015). The highest enrichment of *nse3-RE* upregulated protein-coding genes was identified for CESR (Core Environmental Stress Response)-induced genes and different stress module pathways (Figure 5A, Table S4). To refine these findings, we applied the same methodology used for the aforementioned factors, comparing significantly upregulated genes from our RNA-seq data with published microarray data of CESR-induced genes (Chen et al. 2003) and RNA-seq data for the primary stress-response transcription factor, Atf1 (Basu et al. 2022). Consistent with AnGeLi results, *nse3-RE*-upregulated genes showed a strong overlap with the CESR-induced genes (47%) and genes dependent on the stress-response transcription factor Atf1 (51%) (Figure 5B). In addition, we found that Atf1p localized to promoter regions of the upregulated protein-coding genes (Figure S4A).

**Figure 5.**
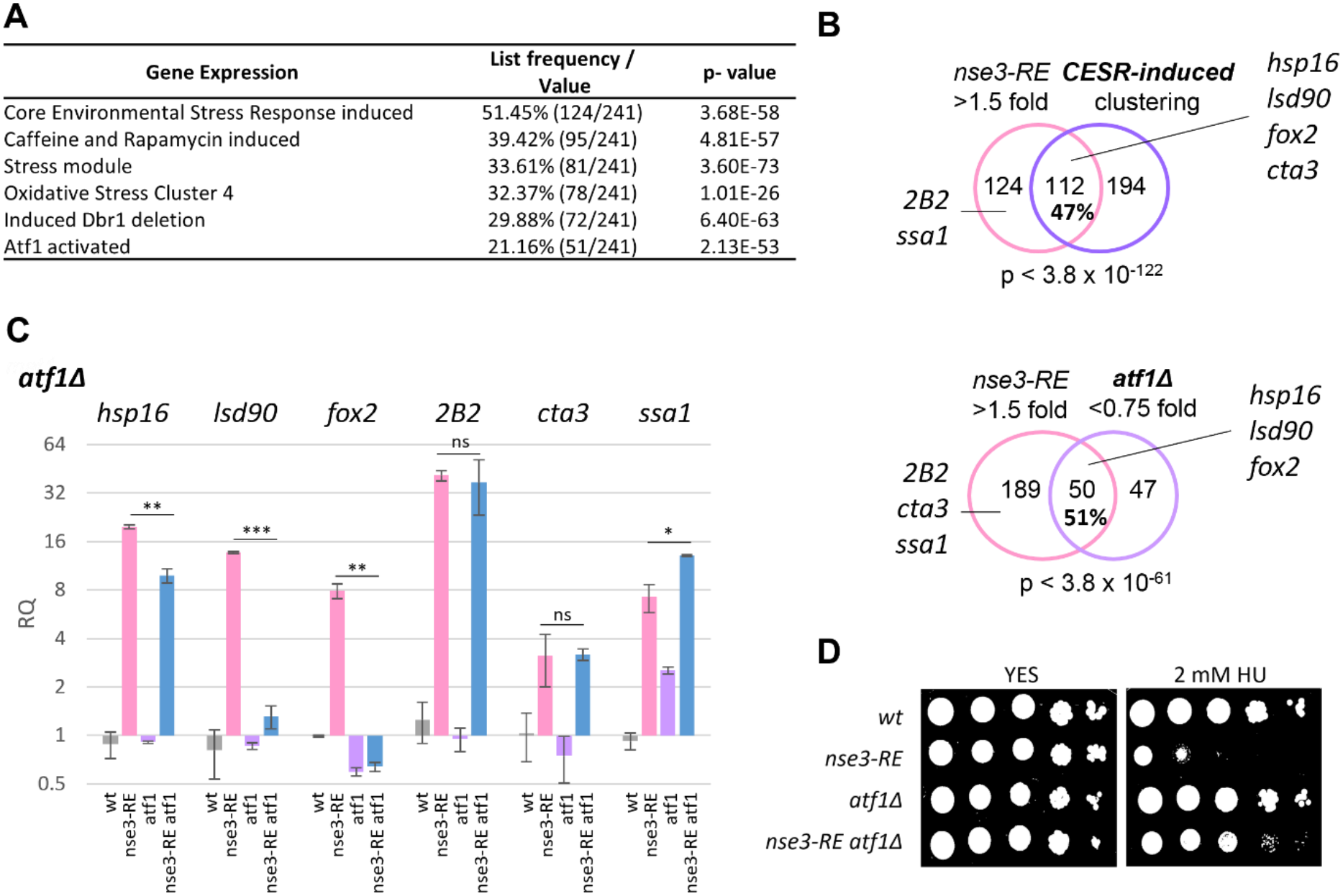
Atf1-dependent suppression of the *nse3-RE* upregulation at selected loci. (**A**) AnGeLi gene enrichment analysis of the *nse3-RE* upregulated genes (Bitton et al. 2015). (**B**) Overlap between genes upregulated >1.5-fold in *nse3-RE* and those induced under stress conditions (CESR, Chen 2003) and downregulated in atf1-depleted cells (Basu et al. 2022). Only genes represented in both datasets were compared. P-values indicate the probability of observing the overlap by chance (calculated using http://nemates.org/MA/progs/overlap_stats.html). (**C**) Genetic interactions in the gene-expression assay show suppression by Atf1 deletion. Indicated strains were analyzed as in Figure 2. (**D**) Atf1 suppresses the *nse3-RE* sensitivity to HU. *S*. *pombe* strains were grown to OD600 ≈ 1, tenfold serially diluted, and spotted onto YES medium containing the indicated concentration of HU. Plates were incubated at 28°C for 3 days.

CESR genes represent a universal stress response, primarily regulated by the stress-activated protein kinase Sty1 and the transcription factor Atf1 (Chen et al. 2003). Notably, deletion of either Atf1 or its upstream activators, the Sty1 or Wis1 MAP kinases (Figure S4B), was epistatic to or suppressed the *nse3-RE* transcriptome defects (Figures 5C and S4C, D). Moreover, *atf1Δ* suppressed the HU sensitivity of *nse3-RE* (Figures 5D and S3D), suggesting that loss of Atf1-dependent transcription reduces replication stress induced by collisions with transcription. Given the epistatic relationship between the SMC5/6 complex and replication fork protection factors, transcription factor Atf1, and TRC-relieving factor Dcr1, we hypothesize that SMC5/6 contributes to preventing TRCs.

## Discussion

Our previous work uncovered a relationship between recombination and transcription (Misova et al. 2021) and notably demonstrated an association between the SMC5/6 complex and the conserved transcriptional coactivator SAGA (Mahrik et al. 2023). To understand these relationships further, we first performed RNA-seq analysis of the *nse3-RE* mutant and found widespread upregulation of transcripts. The comparison of the *nse3-RE* transcription profile with our *dbl2Δ* and other (*clr6-1*, *mus81Δ, fml1Δ, rad51Δ*) datasets showed substantial overlaps (Figures 2 and S2), suggesting involvement of processes associated with chromatin maintenance, homologous recombination, and replication fork stability. Genetic analysis further supported an epistatic relationship of SMC5/6 to replication fork stability factors, suggesting that transcriptional deregulation may arise as a consequence of defects in replication-associated chromosome metabolism rather than from a direct role of SMC5/6 at the affected loci. In addition, our previous ChIP-seq data showed no correlation between SMC5/6 localization to protein-coding gene loci and loci affected in the *nse3-RE* mutant (Figure S5; (Mahrik et al. 2023), further corroborating an indirect role of SMC5/6 in repression of those protein-coding genes. A similar conclusion was recently made for the function of human SMC5/6 in the regulation of transcription (Silva et al. 2026).

While our previously described Dbl2-dependent pathway acted largely independently of SMC5/6, mutations affecting factors involved in the stabilization and processing of stalled replication forks (including Fml1 and Mus81) displayed epistatic or suppressive interactions with *nse3-RE* (Figures 2 and S2). This difference (together with the additive effect of *rad54Δ*) separates the transcriptional phenotype from homologous recombination in general and instead links it specifically to replication-associated functions of recombination proteins (Chen et al. 2009; Bonner et al. 2016; Lafuente-Barquero et al. 2017; Roy et al. 2024; Wu et al. 2026). The observed physical interaction between Fml1 and the Nse3 subunit of SMC5/6 (Figure 2D) provides additional support for a direct functional connection between SMC5/6 and pathways that protect challenged replication forks.

Another line of evidence comes from the comparison of transcription upregulation and hydroxyurea sensitivities (Figures 2 and 3). Factors that behaved additively with *nse3-RE* at the transcriptional level also tended to show additive HU phenotypes, whereas epistatic or suppressive transcriptional interactions were mirrored by suppression of HU sensitivity. This parallel behaviour suggests that transcriptional upregulation may reflect a broader defect in replication-stress management. Particularly intriguing is the observation that deletion of several pathway components alleviated the HU sensitivity of the hypomorphic *nse3-RE* mutant. Such suppression is consistent with the notion that a partially functional SMC5/6 complex may generate aberrant intermediates or interfere with alternative processing pathways, whereas complete pathway inactivation forces cells to channel replication-associated lesions into more tolerable routes (Chavez et al. 2011; Tapia-Alveal and O’Connell 2011).

The involvement of Dcr1 provides further insight into the nature of the underlying defect (Figure 4). Dcr1 is known to alleviate transcription-replication conflicts by removing stalled RNA polymerase II complexes (Zaratiegui et al. 2011; Castel et al. 2014; Lafon et al. 2015; Poli et al. 2016; Prendergast et al. 2020; Cheng et al. 2025 Oct 28). The substantial overlap between *nse3-RE* and *dcr1Δ* transcriptomes, together with the epistatic transcriptional relationship and suppression of HU sensitivity in the double mutant, places Dcr1 within the same functional network as SMC5/6. These findings strongly suggest that TRCs represent a substantial source of genome instability in cells with impaired SMC5/6 function. Consistent with that, recently published data define the activity of the human SMC5/6 complex in the resolution of TRCs by loading of the FANCM factor when the replication fork meets transcription (Wu et al. 2026). Our finding that Fml1, the *S. pombe* ortholog of FANCM helicase, is epistatic to the SMC5/6 complex and interacts with its Nse3 subunit suggests that yeast and humans rely on similar mechanisms to resolve TRCs.

Our analysis of stress-response pathways points in the same direction, as upregulated genes in *nse3-RE* were highly enriched for CESR targets and Atf1-dependent transcripts (Figures 5 and S4). Genetic removal of Atf1 or its upstream activators Sty1 and Wis1 suppressed or was epistatic to the transcriptional defects, and deletion of Atf1 also alleviated HU sensitivity. The most likely explanation is that excessive transcription itself contributes to the replication-associated defects of *smc5/6* mutants. In this model, primary replication fork instability in *smc5/6* mutants activates the Atf1-dependent stress programme. Stress response activation increases transcriptional activity and elevates the probability of conflicts between RNA polymerases and replication forks (Figure 6). Consistent with this, it was shown that the stress response is activated upon misregulation of heterochromatin (Larkin et al. 2024), the most affected regions in *smc5/6* mutants (Ampatzidou et al. 2006) in *S. pombe*. Reduction of Atf1-dependent transcription would consequently diminish collision frequency and partially restore replication-fork progression. Collectively, our data demonstrate that the transcriptional deregulation in *smc5/6* mutants is both a consequence of replication fork instability and an active driver of transcription-replication conflicts, establishing a self-reinforcing feedback loop that compromises genome integrity.

**Figure 6.**
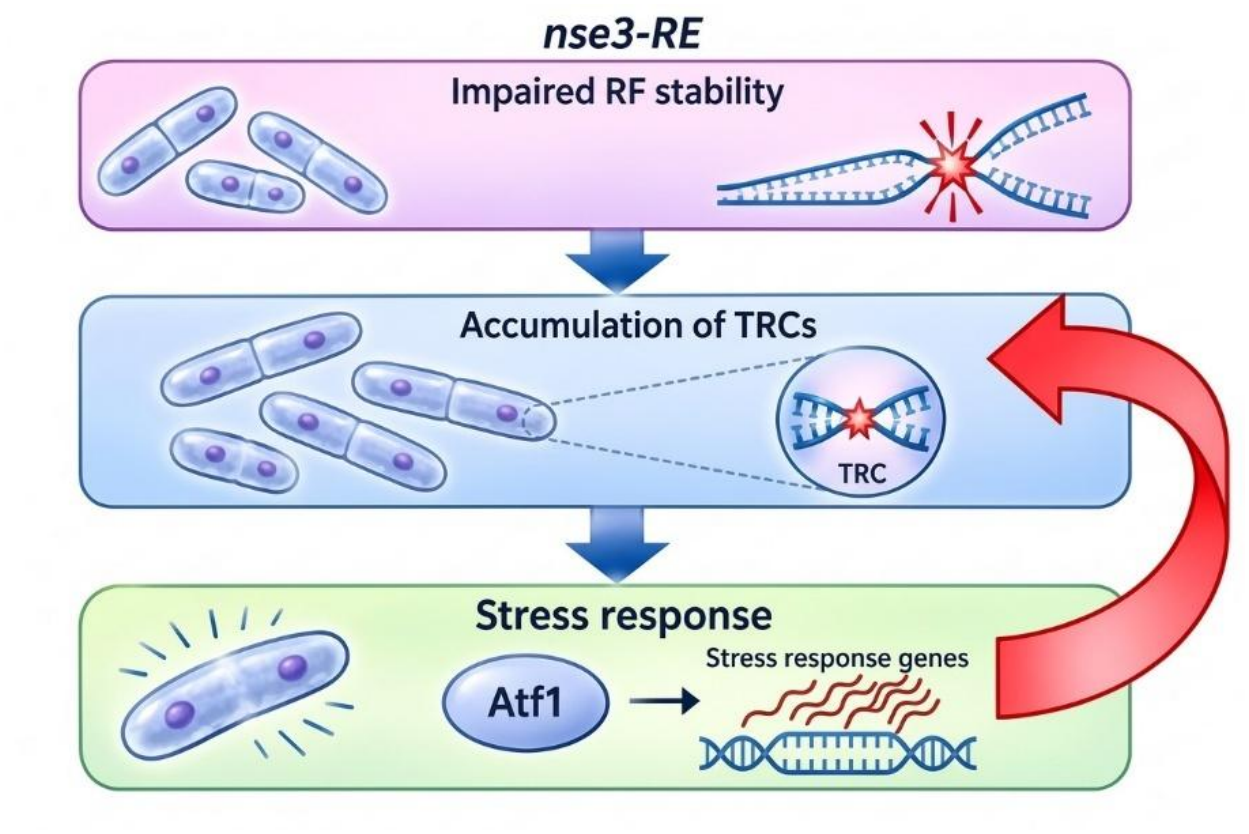
Schematic model of the SMC5/6-dependent upregulation. SMC5/6 loads onto stalled replication forks and positive supercoiling at TRCs. Once localized, SMC5/6 coordinates the activity of multiple associated factors to stabilize RF and limit transcription–replication conflicts. In the *nse3-RE* mutant cells, impaired RF stabilization and increased TRCs due to improper resolution activate a stress response. Stress gene transcription further exacerbates TRCs resolution, forming a self-reinforcing feedback loop.

## Abbreviations

CESR: Core Environmental Stress Response
ChIP: chromatin immunoprecipitation
HU: hydroxyurea
ncRNA: non-coding RNA
RF: replication fork
SMC: Structural Maintenance of Chromosomes
TRC: Transcription-replication conflicts

## Data availability statement

The strains and plasmids that were generated for this study are available from the corresponding author. The raw RNA-seq data that support the findings of this study are available from the Gene Expression Omnibus database (https://www.ncbi.nlm.nih.gov/geo/) under the accession number GSE358640. The raw ChIP-seq data are available from the ArrayExpress (https://www.ebi.ac.uk/) database under the accession number E-MTAB-12401.

Supplemental material is available at GENETICS online.

## Acknowledgements

We thank Jurg Bahler and Martin Prevorovsky for providing the *sty1*Δ yeast strain.

## Author contributions

BS designed and performed the experiments. PK conceived and designed the initial study and performed initial experiments. PK and JJP wrote the manuscript. SP conducted all bioinformatic analyses. VN, LM, IS, and SBP performed initial experiments. All authors contributed to the manuscript revision and approved the final version for submission.

## Supporting information

Additional supporting information may be found online in the Supporting Information section at the end of the article.

Figure S1. Differentially expressed (DE) genes in *nse3-RE* are positioned significantly closer to LTR elements than non-differentially expressed (NDE) genes

Figure S2. Genetic interactions in gene-expression assays reveal Rad51 cooperating with the SMC5/6 complex

Figure S3. Genetic interactions in DNA-damage sensitivity assays

Figure S4. *nse3-RE* transcriptional defects depend on the Atf1 pathway

Figure S5. *nse3-RE* chromatin mislocalization does not correlate with transcription

Table S1. *S. pombe* strains used in this study

Table S2. Primers used in this study

Table S3. Differentially expressed genes in nse3-RE relative to wild type

Table S4. Gene set enrichment analysis of the nse3-RE upregulated protein-coding genes by AnGeLi

## References

Ampatzidou E, Irmisch A, O’Connell MJ, Murray JM. 2006. Smc5/6 Is Required for Repair at Collapsed Replication Forks. Mol Cell Biol. 26(24):9387–9401. doi:10.1128/MCB.01335-06.

Anderson HE, Wardle J, Korkut SV, Murton HE, López-Maury L, Bähler J, Whitehall SK. 2009. The fission yeast HIRA histone chaperone is required for promoter silencing and the suppression of cryptic antisense transcripts. Mol Cell Biol. 29(18):5158–5167. doi:10.1128/MCB.00698-09.

Andrews EA, Palecek J, Sergeant J, Taylor E, Lehmann AR, Watts FZ. 2005. Nse2, a component of the Smc5-6 complex, is a SUMO ligase required for the response to DNA damage. Mol Cell Biol. 25(1):185–196. doi:10.1128/MCB.25.1.185-196.2005.

Basu S, Ghosh P, Ghosal A, Datta S, Sundaram G. 2022. Transcription factor Atf1-dependent degradation of the mitotic cyclin Cdc13 is regulated by multiple factors in Schizosaccharomyces pombe. FEBS Lett. 596(16):2021–2030. doi:10.1002/1873-3468.14439.

Bitton DA, Schubert F, Dey S, Okoniewski M, Smith GC, Khadayate S, Pancaldi V, Wood V, Bähler J. 2015. AnGeLi: A Tool for the Analysis of Gene Lists from Fission Yeast. Front Genet. 6:330. doi:10.3389/fgene.2015.00330.

Bonfield JK, Marshall J, Danecek P, Li H, Ohan V, Whitwham A, Keane T, Davies RM. 2021. HTSlib: C library for reading/writing high-throughput sequencing data. GigaScience. 10(2):giab007. doi:10.1093/gigascience/giab007.

Bonner JN, Choi K, Xue X, Torres NP, Szakal B, Wei L, Wan B, Arter M, Matos J, Sung P, et al. 2016. Smc5/6 Mediated Sumoylation of the Sgs1-Top3-Rmi1 Complex Promotes Removal of Recombination Intermediates. Cell Rep. 16(2):368–378. doi:10.1016/j.celrep.2016.06.015.

Castel SE, Ren J, Bhattacharjee S, Chang A-Y, Sánchez M, Valbuena A, Antequera F, Martienssen RA. 2014a. Dicer promotes transcription termination at sites of replication stress to maintain genome stability. Cell. 159(3):572–583. doi:10.1016/j.cell.2014.09.031.

Chavez A, Agrawal V, Johnson FB. 2011. Homologous recombination-dependent rescue of deficiency in the structural maintenance of chromosomes (Smc) 5/6 complex. J Biol Chem. 286(7):5119–5125. doi:10.1074/jbc.M110.201608.

Chen D, Toone WM, Mata J, Lyne R, Burns G, Kivinen K, Brazma A, Jones N, Bähler J. 2003. Global Transcriptional Responses of Fission Yeast to Environmental Stress. Mol Biol Cell. 14(1):214–229. doi:10.1091/mbc.E02-08-0499.

Chen Y-H, Choi K, Szakal B, Arenz J, Duan X, Ye H, Branzei D, Zhao X. 2009. Interplay between the Smc5/6 complex and the Mph1 helicase in recombinational repair. Proc Natl Acad Sci U S A. 106(50):21252– 21257. doi:10.1073/pnas.0908258106.

Cheng T, Roche B, Abderahmane F, Touat-Todeschini L, Fréon K, Lakhani AA, Bhattacharjee S, Spielmann LG, Jenen E, Choi C, et al. 2025 Oct 28. Transcription-replication conflict resolution by nuclear RNA interference. Mol Cell.:S1097-2765(25)00821-4. doi:10.1016/j.molcel.2025.10.003.

Etheridge TJ, Villahermosa D, Campillo-Funollet E, Herbert AD, Irmisch A, Watson AT, Dang HQ, Osborne MA, Oliver AW, Carr AM, et al. 2021. Live-cell single-molecule tracking highlights requirements for stable Smc5/6 chromatin association in vivo. Heyer W-D, Struhl K, Heyer W-D, editors. eLife. 10:e68579. doi:10.7554/eLife.68579.

Hansen KR, Burns G, Mata J, Volpe TA, Martienssen RA, Bähler J, Thon G. 2005. Global effects on gene expression in fission yeast by silencing and RNA interference machineries. Mol Cell Biol. 25(2):590–601. doi:10.1128/MCB.25.2.590-601.2005.

Jeppsson K, Pradhan B, Sutani T, Sakata T, Umeda Igarashi M, Berta DG, Kanno T, Nakato R, Shirahige K, Kim E, et al. 2024. Loop-extruding Smc5/6 organizes transcription-induced positive DNA supercoils. Mol Cell. 84(5):867–882.e5. doi:10.1016/j.molcel.2024.01.005.

Kim D, Langmead B, Salzberg SL. 2015. HISAT: a fast spliced aligner with low memory requirements. Nat Methods. 12(4):357–360. doi:10.1038/nmeth.3317.

Kolesar P, Paliavoi S, Stefanovie B, Palecek JJ. 2026. Homologous recombination mutants cause differing lethality between h− and h+ Schizosaccharomyces pombe strains due to mat1 heterochromatin. FEBS J. 293(17):5205–5220. doi:10.1111/febs.70507.

Kolesar P, Stejskal K, Potesil D, Murray JM, Palecek JJ. 2022. Role of Nse1 Subunit of SMC5/6 Complex as a Ubiquitin Ligase. Cells. 11(1):165. doi:10.3390/cells11010165.

Lafon A, Taranum S, Pietrocola F, Dingli F, Loew D, Brahma S, Bartholomew B, Papamichos-Chronakis M. 2015. INO80 Chromatin Remodeler Facilitates Release of RNA Polymerase II from Chromatin for Ubiquitin-Mediated Proteasomal Degradation. Mol Cell. 60(5):784–796. doi:10.1016/j.molcel.2015.10.028.

Lafuente-Barquero J, Luke-Glaser S, Graf M, Silva S, Gómez-González B, Lockhart A, Lisby M, Aguilera A, Luke B. 2017. The Smc5/6 complex regulates the yeast Mph1 helicase at RNA-DNA hybrid-mediated DNA damage. Storici F, editor. PLOS Genet. 13(12):e1007136. doi:10.1371/journal.pgen.1007136.

Larkin A, Kunze C, Seman M, Levashkevich A, Curran J, Morris-Evans D, Lemieux S, Khalil AS, Ragunathan K. 2024. Mapping the dynamics of epigenetic adaptation in S. pombe during heterochromatin misregulation. Dev Cell. 59(16):2222–2238.e4. doi:10.1016/j.devcel.2024.07.006.

Mahrik L, Stefanovie B, Maresova A, Princova J, Kolesar P, Lelkes E, Faux C, Helmlinger D, Prevorovsky M, Palecek JJ. 2023. The SAGA histone acetyltransferase module targets SMC5/6 to specific genes. Epigenetics Chromatin. 16:6. doi:10.1186/s13072-023-00480-z.

Misova I, Pitelova A, Budis J, Gazdarica J, Sedlackova T, Jordakova A, Benko Z, Smondrkova M, Mayerova N, Pichlerova K, et al. 2021. Repression of a large number of genes requires interplay between homologous recombination and HIRA. Nucleic Acids Res. 49(4):1914–1934. doi:10.1093/nar/gkab027.

Moreno S, Klar A, Nurse P. 1991. [56] Molecular genetic analysis of fission yeast Schizosaccharomyces pombe. In: Methods in Enzymology. Vol. 194. Elsevier. p. 795–823. [accessed 2025 Sept 28]. https://linkinghub.elsevier.com/retrieve/pii/007668799194059L.

Nugent RL, Johnsson A, Fleharty B, Gogol M, Xue-Franzén Y, Seidel C, Wright AP, Forsburg SL. 2010. Expression profiling of S. pombe acetyltransferase mutants identifies redundant pathways of gene regulation. BMC Genomics. 11:59. doi:10.1186/1471-2164-11-59.

Paleček JJ, Vondrová L, Zábrady K, Otočka J. 2019. Multicomponent Yeast Two-Hybrid System: Applications to Study Protein-Protein Interactions in SMC Complexes. Methods Mol Biol. 2004:79–90. doi:10.1007/978-1-4939-9520-2_7.

Peng XP, Zhao X. 2023. The multi-functional Smc5/6 complex in genome protection and disease. Nat Struct Mol Biol. 30(6):724–734. doi:10.1038/s41594-023-01015-6.

Petersen J, Russell P. 2016. Growth and the Environment of Schizosaccharomyces pombe. Cold Spring Harb Protoc. 2016(3):pdb.top079764. doi:10.1101/pdb.top079764.

Poli J, Gerhold C-B, Tosi A, Hustedt N, Seeber A, Sack R, Herzog F, Pasero P, Shimada K, Hopfner K-P, et al. 2016. Mec1, INO80, and the PAF1 complex cooperate to limit transcription replication conflicts through RNAPII removal during replication stress. Genes Dev. 30(3):337–354. doi:10.1101/gad.273813.115.

Pradhan B, Kanno T, Umeda Igarashi M, Loke MS, Baaske MD, Wong JSK, Jeppsson K, Björkegren C, Kim E. 2023. The Smc5/6 complex is a DNA loop-extruding motor. Nature. 616(7958):843–848. doi:10.1038/s41586-023-05963-3.

Prendergast L, McClurg UL, Hristova R, Berlinguer-Palmini R, Greener S, Veitch K, Hernandez I, Pasero P, Rico D, Higgins JMG, et al. 2020. Resolution of R-loops by INO80 promotes DNA replication and maintains cancer cell proliferation and viability. Nat Commun. 11(1):4534. doi:10.1038/s41467-020-18306-x.

Ramírez F, Ryan DP, Grüning B, Bhardwaj V, Kilpert F, Richter AS, Heyne S, Dündar F, Manke T. 2016. deepTools2: a next generation web server for deep-sequencing data analysis. Nucleic Acids Res. 44(W1):W160–W165. doi:10.1093/nar/gkw257.

Roy S, Adhikary H, D’Amours D. 2024. The SMC5/6 complex: folding chromosomes back into shape when genomes take a break. Nucleic Acids Res. 52(5):2112–2129. doi:10.1093/nar/gkae103.

Sergeant J, Taylor E, Palecek J, Fousteri M, Andrews EA, Sweeney S, Shinagawa H, Watts FZ, Lehmann AR. 2005. Composition and architecture of the Schizosaccharomyces pombe Rad18 (Smc5-6) complex. Mol Cell Biol. 25(1):172–184. doi:10.1128/MCB.25.1.172-184.2005.

Silva RS, Morea A, Lembo G, Nunomiya A, Lucini F, Iannelli F, Crosetto N, Ferrari F, Branzei D. 2026 Nov 20. SMC5/6 safeguards chromatin compartments and TAD boundaries for genome stability. Nat Commun. doi:10.1038/s41467-026-79493-7. [accessed 2026 Dec 10]. https://www.nature.com/articles/s41467-026-79493-7.

Tapia-Alveal C, O’Connell MJ. 2011. Nse1-dependent recruitment of Smc5/6 to lesion-containing loci contributes to the repair defects of mutant complexes. Mol Biol Cell. 22(23):4669–4682. doi:10.1091/mbc.E11-03-0272.

Wu T, Li Y, Zhao Y, Bournique E, Ortega P, Nie M, Wang Y, Wang H, Buisson R, Hickson ID, et al. 2026. The SMC5/SMC6 complex is critical for resolving R-loop-induced transcription-replication conflicts. Nucleic Acids Res. 54(2):gkaf1537. doi:10.1093/nar/gkaf1537.

Zabrady K, Adamus M, Vondrova L, Liao C, Skoupilova H, Novakova M, Jurcisinova L, Alt A, Oliver AW, Lehmann AR, et al. 2016. Chromatin association of the SMC5/6 complex is dependent on binding of its NSE3 subunit to DNA. Nucleic Acids Res. 44(3):1064–1079. doi:10.1093/nar/gkv1021.

Zaratiegui M, Castel SE, Irvine DV, Kloc A, Ren J, Li F, de Castro E, Marín L, Chang A-Y, Goto D, et al. 2011. RNAi promotes heterochromatic silencing through replication-coupled release of RNA Pol II. Nature. 479(7371):135–138. doi:10.1038/nature10501.

